# A Nextflow pipeline to identify long reads with antibiotic resistance genes and infer taxonomy

**DOI:** 10.64898/2026.11.30.770138

**Authors:** Timo R. J. Dijkstra, Frank Harders, Valcek Adam, Dirkjan Schokker

## Abstract

Identifying antimicrobial resistance genes (ARGs) in complex metagenomic samples is challenging. Therefore, assembly-free methods using long-read sequencing became popular. Here, we developed a Nextflow-implemented pipeline that identifies an ARG and leverages the full read to assign taxonomy. The workflow was compared to two other long-read ARG classifiers and validated by an *in silico* created ONT library that mimics different basecalling models. The high accuracy (HAC) library resulted in >95% correct ARG classification. HAC and super accuracy models correctly labelled 99% of reads with an ARG as ARG-containing (sensitivity). Taxonomic classification was highly species-dependent but was unaffected by masking ARGs into an N-region. When applying the workflow to a real-world dataset, many ARG-containing reads were identified that reveal new patterns in the data. Taken together, HAC basecalling is sufficient for accurately identifying ARGs. Although taxonomic assignment from raw reads is difficult, this workflow demonstrates efficacy for low-prevalent environmental settings.

**Availability & implementation:** The workflow is freely available on GitLab under the GPLv3 license https://git.wur.nl/implementationandstandardisation/WBVR-contextidentification. The supplementary material is available on the GitLab repository, which can be reached via the following link: https://git.wur.nl/implementationandstandardisation/WBVR-contextidentification/-/blob/main/Supplementary/SupplementaryContextIdentification.pdf. The full analysis is available in the Validation sub-directory: https://git.wur.nl/implementationandstandardisation/WBVR-contextidentification/-/tree/main/Validation

## Statement of Need

Antimicrobial resistance (AMR) is a global One Health challenge [1]. It has been estimated that in 2019, 1.27 million deaths were associated with AMR, and this number can potentially increase to 50 million AMR-associated deaths in 2050 [2,3]. Worldwide surveillance programs aim to combat this predominant One Health problem. These surveillance programs help in policy-making and public health responses [4,5]. Metagenomics has emerged as an important asset in the AMR surveillance toolbox, a technique that involves sequencing the entire environmental microbial community without cultivation [4,6]. However, a key challenge in AMR surveillance is the identification of low-abundance antibiotic resistance genes (ARGs) against a background of millions of non-target reads.

Oxford Nanopore Technologies (ONT) sequencing is a promising, cost-effective technique in AMR surveillance. Although the error rate of ONT sequencing makes it more difficult to identify specific allelic variants, these techniques are readily accessible and enable rapid diagnostics [7]. On top of that, long reads have several benefits in comparison to short reads. First, they can span entire ARGs, enabling the choice to skip the assembly of the reads. Second, long reads provide genomic context, helping to infer whether reads originate from the chromosome or plasmid, and putatively identify mobile genetic elements. Third, the non-ARG-coding sequence qualifies for taxonomic classification.

There are two main approaches for analysing metagenomic AMR data [8]; 1) assembling the reads into metagenomic assembled genomes and then searching for ARGs, or 2) directly aligning the reads against an AMR database. On the one hand, assembly-based approaches achieve higher precision in well-covered regions but may fail to recover ARGs from low-abundance taxa or complex samples where read depth is insufficient for contiguous sequence (contig) construction. It has been demonstrated that current assembly tools cannot accurately handle high-complexity samples for the recovery of a variety of ARGs [9–11]. On the other hand, there is the alignment-based approach, which considers each read as an independent observation, meaning even a single read spanning an ARG is detectable. This is an advantage in AMR surveillance where ARGs are present at relatively low abundances. However, the downside is that sequencing resolution decreases, making it hard to detect point mutations [12], and the information on the genomic context is less than in an assembly approach [4]. Combining both methods gives a middle ground solution in which reads are assembled into contigs for maximally achievable taxonomic resolution [13]. Still, this approach has drawbacks, especially in the context of short-reads and the level of complexity that is associated with environmental samples [11,13].

Throughout the years, several tools have been developed to help identify ARGs from sequencing data. Early workflows such as NastyBugs and ResPipe were optimized for short-read data, relying on conservative gene regions or specific alignment tools (Magic-BLAST) that do not leverage the structural benefits of long ONT reads [14–16]. HybridAMRgenotyping addresses accuracy by combining short and long-read sequencing data [17], but this does not benefit from the quick and cost-effective ONT-only approach. Amira is a recent tool designed for AMR genotyping from long reads. It is optimised for clinical isolate sequencing [18]. However, it is not optimized for metagenomic analysis. *K-mer alignment* (KMA) is an algorithm specifically designed to work well with redundant databases, such as an AMR database. [19]. Argo is the first workflow that leverages the full long-read to identify and quantify ARGs in complex environmental metagenomes at the species-level [12]. Argo’s core design is built around the concept of whether reads overlap. It clusters reads together and assigns reads collectively, rather than individually. Although it results in highly confident taxonomic inferences, the algorithm either assigns a cluster at species rank or no rank. So, this potentially results in many reads that are either not clustered or cannot be identified at species resolution. Several recent tools include an assemble-into-contig strategy. FLUPOULmeta [8] addresses the problem that closely related strains are often collapsed into a single consensus, therefore missing strain-level variations. FLUPOULmeta combines a read-mapping strategy with an assembly strategy and leverages DNA methylation signatures to precisely group contigs, enabling strain haplotyping. MADRe also focuses on contigs, designed to solve the taxonomic classification challenge of long-read metagenomic analysis. The pipeline combines assembly-driven reference database reduction with a mapping-based read reassignment approach to resolve ambiguous read mappings and improve classification accuracy [20]. Finally, PathoFact 2.0 is a workflow that takes contigs or protein FASTA files, predicts ORFs, dereplicates the proteins, and screens them in parallel for ARGs, virulence factors, and toxin-associated proteins [21]. The questions that remain are whether ARGs can be directly identified from reads in a metagenomic ONT dataset, enabling quantitative information as well, and what the ability is to use the genomic context at the read level to accurately classify taxonomy.

To address the need for a long-read AMR context identifier, we developed a Nextflow pipeline, named ContextIdentifier. In this workflow, the aim is to leverage the full ONT read to acquire ARG context, i.e., information based on the flanking non-ARG coding sequence. The workflow consists of a two-stage alignment architecture. First, candidate ARG-containing reads are identified. Second, the precise location of these ARGs is determined within the read. These regions are subsequently masked to suppress noise and used for taxonomic inference. The full read is used to predict whether it originates from the chromosome or the plasmid. This workflow enables resistance profiling, taxonomic inference, and plasmid-versus-chromosome prediction from a single ONT read. We benchmarked this workflow across simulated ONT datasets, evaluated it against two long-read AMR profilers, and applied an AMR use case derived from a public repository, using external data rather than our own.

## Implementation

### Design

The workflow [22] is implemented in *Nextflow* [23], and it takes ONT reads in fastq format as input. These reads are aligned with *minimap2* [version 2.29; -ax map-ont, --secondary=yes, -N 100, -p 0.1 [24,25]] against the *ResFinder* database [downloaded on 10-03-2026 [26]]. This alignment extracts candidate ONT reads that potentially contain an ARG. The parameters allow for loose acceptance criteria. All reads that map and have a divergence score lower than 0.15 are extracted using *samtools view* [version 1.22 [27]], followed by *seqtk subseq* and *seqtk seq* [version 1.5 [28]]. Those reads are used for a second minimap2 alignment [version 2.29; -ax map-ont, --sam-hit-only, --secondary=yes, -N 10000, -p 0.1, -f 0 [24,25]]. However, in this alignment, the filtered ONT reads act as the database, and the ResFinder genes act as the query. This allows for an output format that includes the coordinates of each ARG on the ONT read. Parameters are chosen to allow multiple ARGs on the same read and to allow for multiple instances of the same ARG in case of high sequencing depths. The *minimap2* sam output is converted into a sorted bam file, which is subsequently converted into a bed file by *samtools* [version 1.22 [27]] and *bedtools* [version 2.31.1 [29]], respectively. To account for redundant mapping hits, nearby clusters are merged into a single region with a custom *Python* script (ClusterGenomicIntervals.py [22]). Only regions according to the following criteria are merged into a single cluster: those that map to an identical ARG, overlap with each other, and the alignment regions do not elongate more than five base pairs between each other. The regions of the ONT reads that map with the ResFinder database are masked with *bedtools maskfasta* [version 2.31.1 [29]], resulting in ONT reads containing AMR regions of N-repeats. Reads are discarded that have fewer than five consecutive Ns. These masked ONT reads are used as input for taxonomic classification by *Kraken2* [version 2.17.2; --confidence 0.1 [30]]. The reasoning for using masked reads for taxonomic classification is that ARGs are generally not species-unique [31], and by masking these regions, the noise of *Kraken2* is suppressed, with the aim to increase precision. Different confidence thresholds were evaluated, among which 0.1 was the most optimal with respect to precision and recall. The database can be parsed as a workflow parameter. A custom *Python* script (KrakenClassificationPerRead.py [22]) summarizes the *Kraken2* output and generates a table listing, for each read, the tax id and scientific name. *Kraken2* results are visualized with *Krona* [version 2.8.1 [32]]. To account for the fact that *minimap2* does not handle redundant databases well, *k-mer alignment* (*KMA*) [version 1.6.8; -bcNano, -sam 4, -oa [19]] is implemented to align the filtered ONT reads from the first candidate *minimap2* alignment against the indexed ResFinder database. As described earlier, results are converted from sam to bam, and thereafter into bed format by *samtools* and *bedtools*, respectively. A custom *Python* script (CreateTableAmrHits.py [22]) takes the *KMA* bed file of each sample and creates an ARG hit table in long format. Finally, unmasked ONT reads are predicted to be of chromosomal or plasmid origin using *PlasClass* [version 0.1.1; plasmid score threshold 0.5 [33]]. *PlasClass* was chosen as the best tool based on accurately classifying reads as either chromosomal or plasmid origin among *PlasFlow* [34], *Platon* [35], and *PlasForest* [36].

### Validation

In order to validate the workflow’s performance, ONT reads were simulated *in silico*. First, nine available genomes were selected from NCBI (Table 1). No ResFinder genes were encoded on any of those genomes to prevent noise in the simulation. A custom *Python* script (ArtificiallyInsertResfinderGenes.py [22]) artificially and randomly inserted ten non-overlapping (at least 50bp spacing) ResFinder genes into the bacterial chromosome. Using *BadRead* [version 0.4.1 [37]], ONT reads are simulated *in silico* at different quality tiers (Fail, Fast, HAC, SUP, Perfect [no errors]). All simulations were performed using --error_model nanopore2023 and --qscore_model nanopore2023, except for the ’Perfect’ tier, which utilized --error_model random and --qscore_model ideal. Specific parameterizations are detailed in Table 2. The simulated ONT reads were aligned against the artificially created genome using *minimap2* [version 2.28; -ax map-ont, --secondary=no [24,25]] to get precise coordinates of each read with respect to the genome. Those coordinates are overlaid with the known ARG insertion coordinates, resulting in a per-read ground truth of whether it encodes an ARG. The simulated ONT datasets are run through the workflow [default parameters; core_nt Database (29-11-2023) for taxonomic classification by Kraken2], and the results are compared to the ground truth for taxonomy and ARG encoding. To assess the effect of masking, both the masked and unmasked reads were taxonomically classified by Kraken2.

**Table 1.** Bacteria with their associated accession numbers to validate the workflow.

| **Species** | **Accession** |
|---|---|
| *Bifidobacterium longum* | NC_004307.2 |
| *Buchnera aphidicola* | NC_002528.1 |
| *Chlamydia trachomatis* | NC_000117.1 |
| *Escherichia coli* | NC_000913.3 |
| *Lactobacillus plantarum* | NC_004567.2 |
| *Mycoplasmoides genitalium G37* | NC_000908.2 |
| *Staphylococcus aureus* | NC_007795.1 |
| *Streptococcus pneumoniae* | NC_003098.1 |
| *Thermotoga maritima* | NC_000853.1 |

**Table 2.**
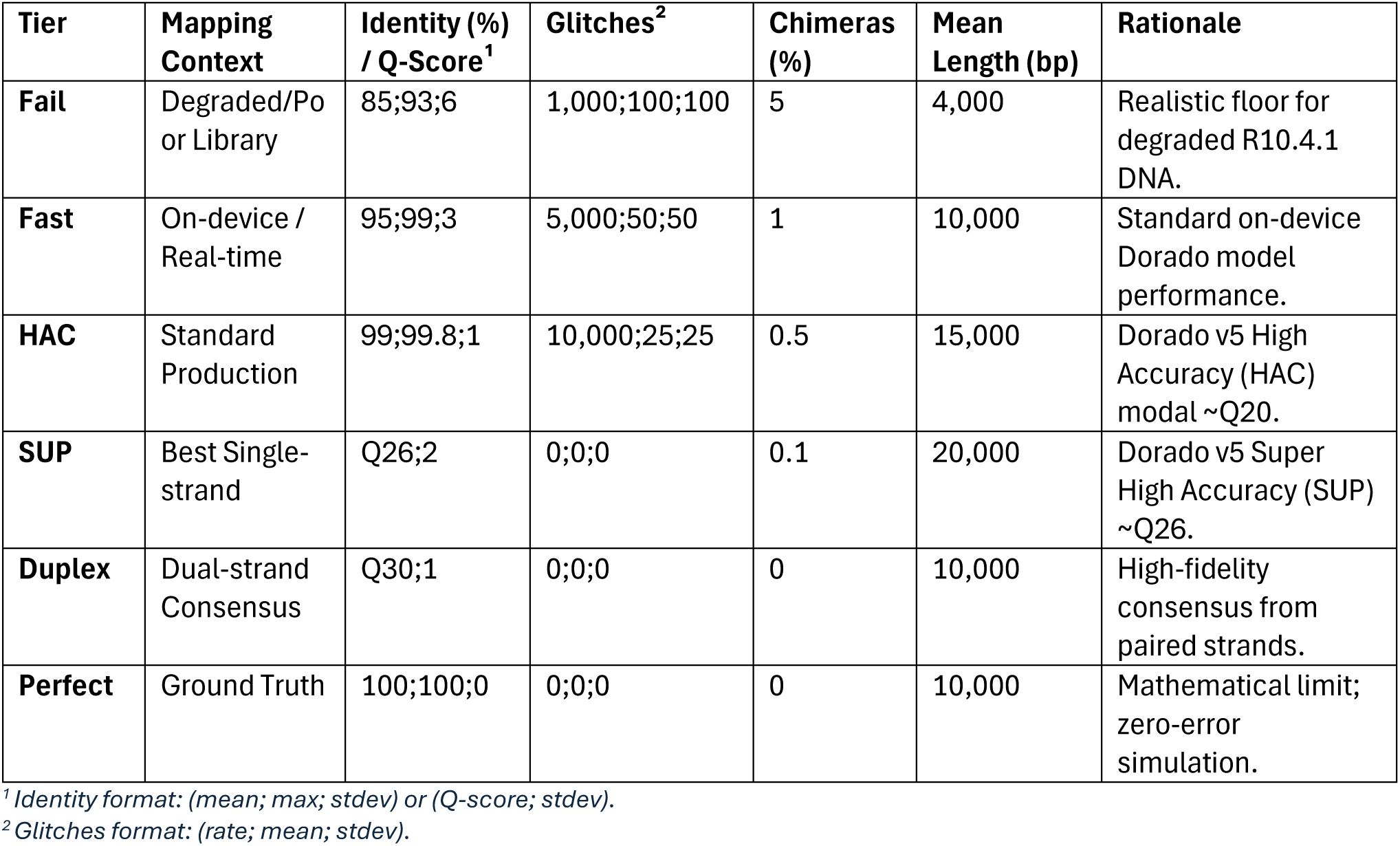
Badread parameters per ONT quality tier read generation.

To benchmark the workflow, the above-mentioned *in silico* simulated ONT dataset (**Table 2**) was used as input for Argo and Amira, two analysis approaches tailored for long-read sequences. Argo analysis ran with default parameters [version 0.2.3 [12]] in combination with the Argo database [Version 2025-05-01 [38]]. Because Amira was primarily designed for isolates, the experimental metagenome mode was enabled to disable filtering [version 0.11.0, --meta [18]]. Amira requires a species-specific reference pan-genome to identify ARGs; however, the authors state that theoretically such a species-specific reference set can be expanded to any species when the focus is only on presence – absence of ARGs rather than taxonomy. Here, the *Escherichia coli* panRG [version 3 [39]] was chosen. Pan-gene names were converted according to Table 3 (S1). For downstream analysis, potential contaminants reported by Amira are considered detections. Additionally, an ARG gene on a read is only counted when it is listed in the final Amira output table.

### Identifying ARGs

The relationship between ONT read quality and the correct identification of the ResFinder gene using KMA was determined. For each gene, the ratio of correct gene predictions to the total number of predictions was calculated (Figure 2). A clear trend is seen, showing that higher-quality data results in more correctly assigned reads. HAC and higher-quality simulated data showed >95% correct gene prediction. The fast and, to an even higher degree, failed data scored significantly worse on correctly assigning the gene. These scores specifically dropped for the different beta-lactam genes. Thus, implying that it is relatively difficult to identify ResFinder genes from a redundant family when the quality equals the fast model, or worse. The HAC model is sufficiently accurate to identify ResFinder genes.

**Figure 1.**
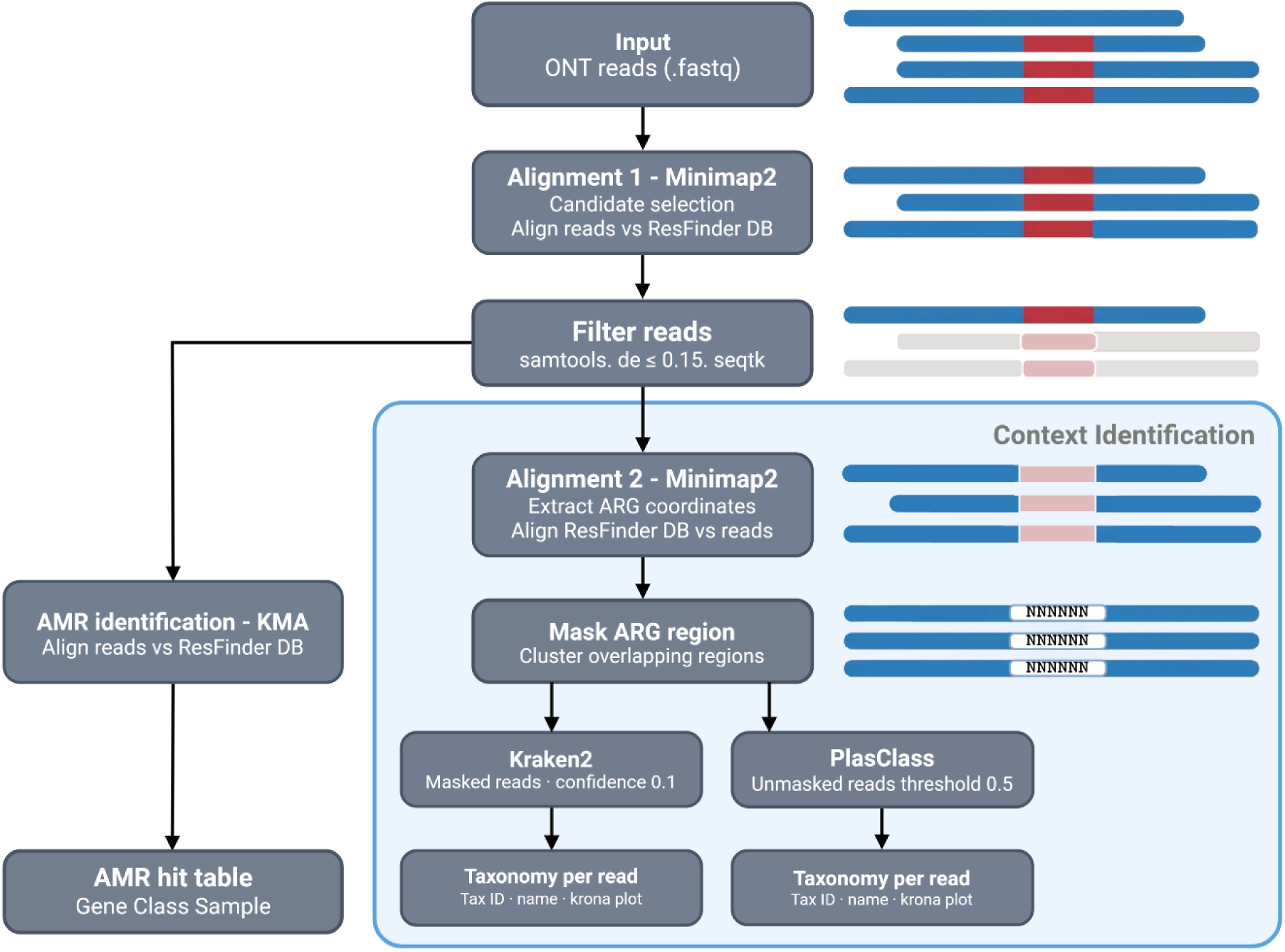
Schematic overview of the bioinformatic workflow. Starting from the top, ONT reads are aligned by Minimap2 to select for candidate ARG-containing reads. Hits are filtered and enter the context identification workflow. Here, a second Minimap2 alignment gets the coordinates of each ARG on the reads. These regions are masked, and the flanking regions drive Kraken2’s taxonomic prediction. The unmasked reads are then used for the prediction of chromosomal or plasmid origin. A separate branch identifies the specific ARG encoded on the read using KMA. Created in BioRender. Dijkstra, T. (2026) https://BioRender.com/jr66mit.

**Figure 2.**
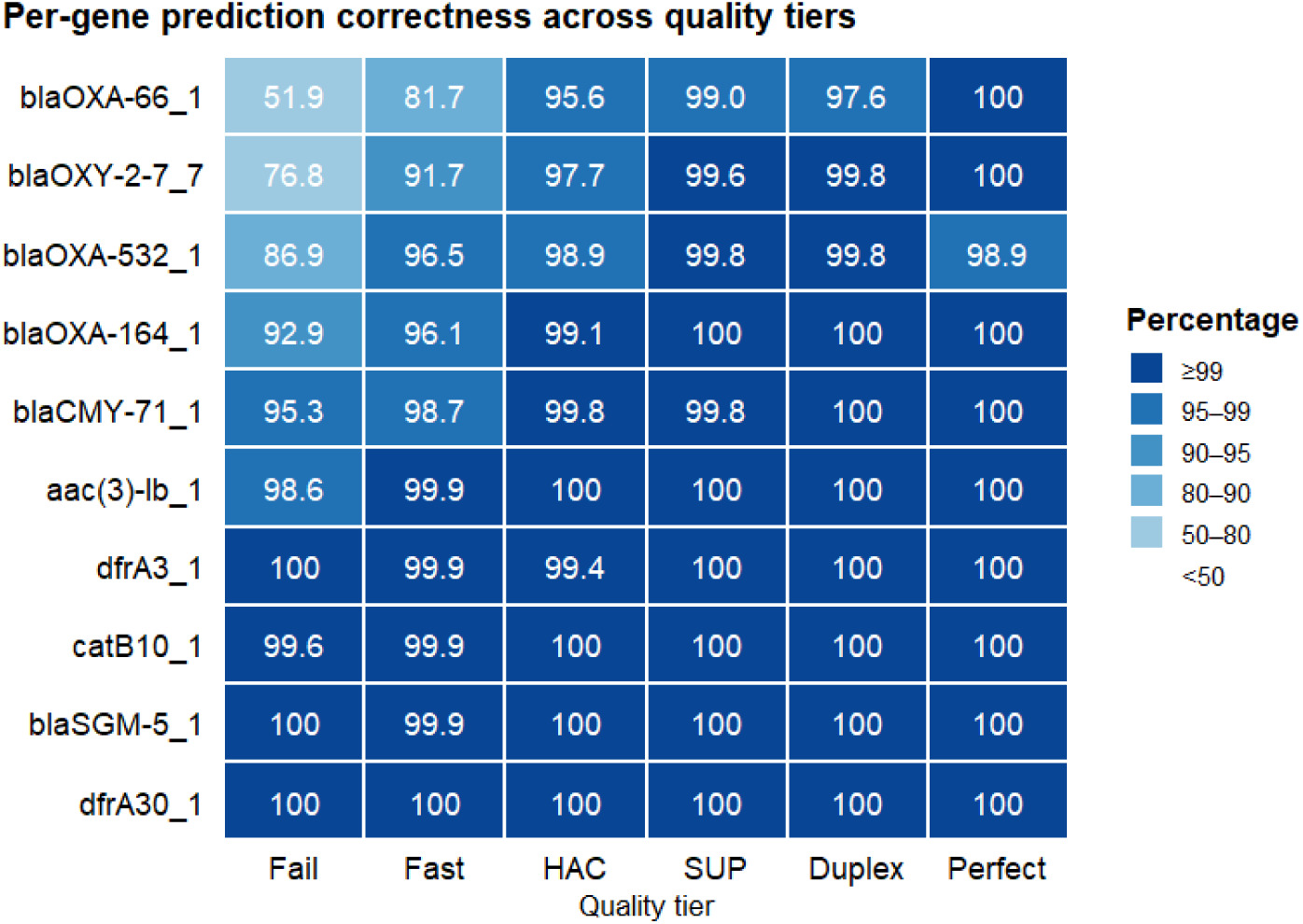
Heatmap of the per-gene prediction correctness across the different ONT quality tiers. For each prediction, it is checked if it matches the truly artificially inserted ResFinder gene. The ratio between correct gene predictions and the number of predictions is denoted as a percentage. Rows are ordered from overall low to high correctness.

The performance of correct ARGs identification was compared to two other long-read AMR profilers. To generalize AMR identification methods, accuracy was calculated on AMR family instead of AMR allele. Except in a few instances, the ContextIdentifier workflow scored 100% accurately for all families (Figure 3). The same applies for Amira, but here must be noted that, in absolute numbers, an order of magnitude fewer reads were classified. Interestingly, no AMR Amira predictions were available for four out of seven perfectly tiered AMR families. Finally, Argo covered predictions across all seven evaluated AMR families. Accuracies were highest for the blaOXY, dfrA, and blaCMY families (>99%). blaOXA was the hardest for Argo to assign, with accuracies dropping below 90%.

**Figure 3.**
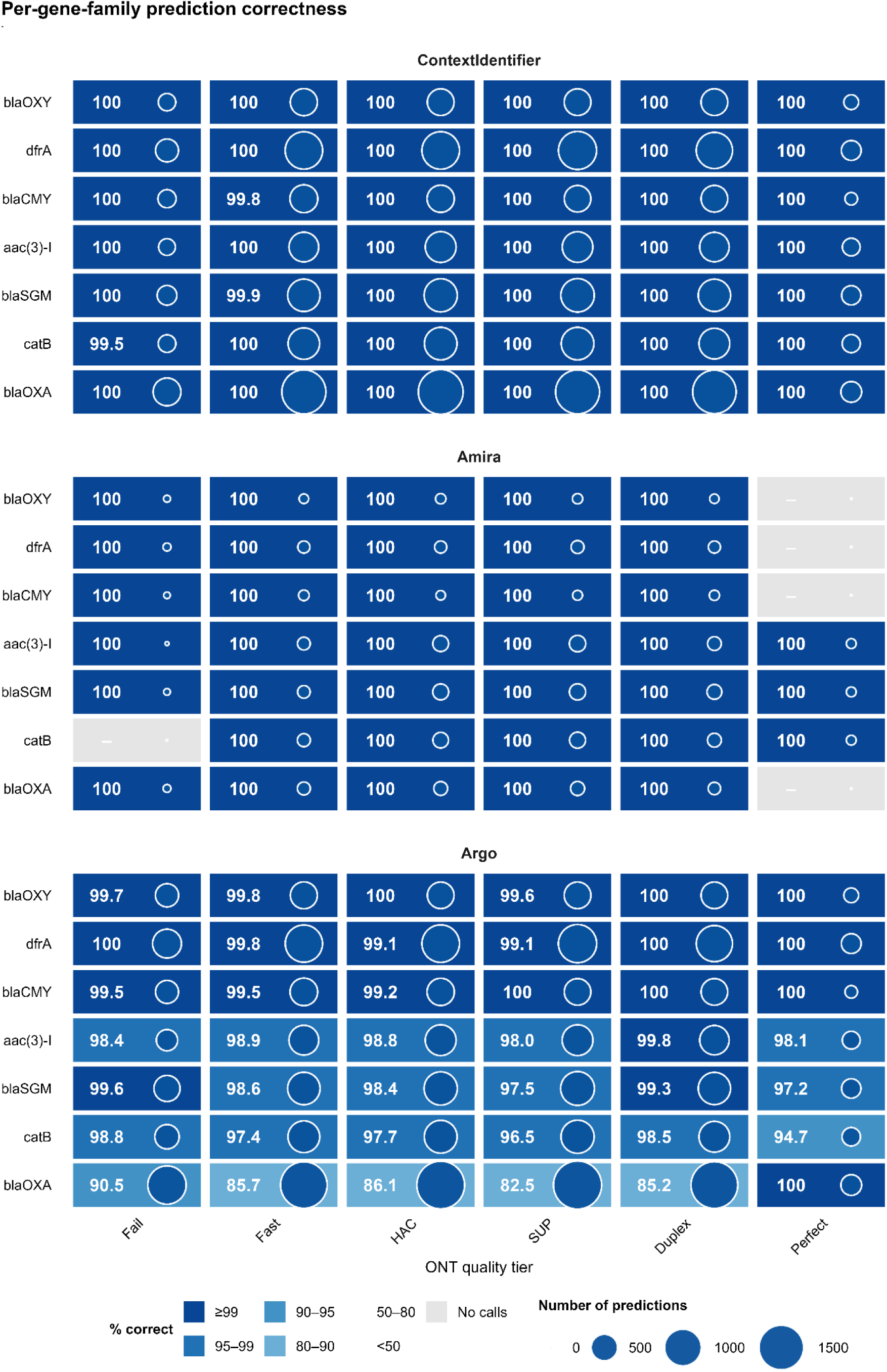
The percentage of correctly predicted gene families (rows) for each tool across different ONT quality tiers (columns), with tile colour indicating correctness and circle size representing the absolute total predictions in discrete bins. Grey tiles indicate gene family and quality tier combinations for which no predictions were available

### Finding ARG-containing reads

The ContextIdentifier workflow addresses the needle-in-the-haystack problem, in which only a very small subset of ONT reads, the ARG-containing reads, are relevant for the AMR-surveillance cause. Thus, there is a high proportion of negatives relative to positives, making sensitivity the most impactful. For each artificially generated ONT read, it was known whether it harboured an ARG. For each ONT quality tier, the sensitivity and specificity were calculated over all nine genomes and for three different methods (Figure 4). In the case of the ContextIdentifier, specificity was ≥99.99% at all quality tiers. In contrast, low-quality ONT reads significantly impacted the sensitivity. Here, the Fail quality tier had a sensitivity of 36%. The sensitivity increased to 96% for the simulated fast-tiered reads. The quality tiers HAC, SUP, Duplex, and Perfect all had a sensitivity of approximately 99%, with SUP having the highest, implying that read length could be the most important feature. To put these metrics in perspective, the performance of finding ARG-containing reads for Argo and Amira has been determined as well. The most striking is the low sensitivity of Amira, which is expressed by the fact that of all 54 simulations, only thirteen resulted in output. On top of that, of these thirteen, seven simulations originated from the *E. coli* chromosome. Argo, on the other hand, performs in both terms of sensitivity as well as specificity comparable to the ContextIdentifier. When zooming in, Argo scores at each quality tier, with failed quality not considered, lower for sensitivity and specificity. Taken together, the ContextIdentifier workflow reliably identifies ONT strands with an ARG.

**Figure 4.**
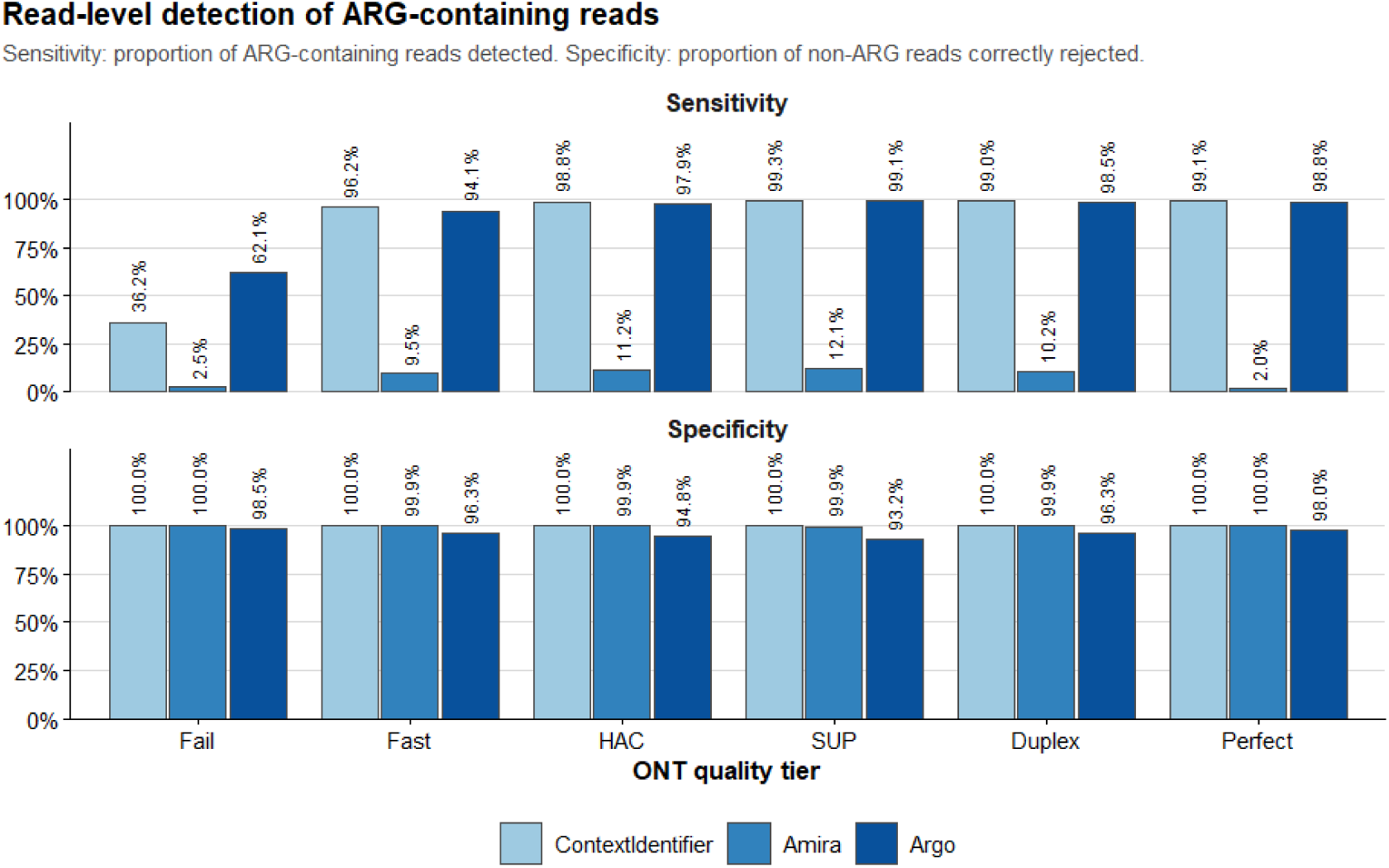
Sensitivity (top) and specificity (bottom) percentages for the in silico simulated ONT datasets at different quality tiers and workflows. Sensitivity defines the ability to identify reads with an ARG. Specificity defines the ability to identify reads without an ARG. Reads of all nine genomes were aggregated.

### Taxonomic identification

A key feature of the ContextIdentifier workflow is the taxonomic prediction of ARG-containing reads based on the non-ARG coding sequence regions. Each chromosomal simulation dataset was compared to its true taxonomic label. Per quality tier, the ratio of correct predictions at the species, genus, and family level is plotted, as well as the unclassified and misclassified reads. This revealed that no major improvement was found between the scenarios where ARGs were masked and remained unmasked (Figure 5A). Zooming in shows that when masking reads, more low-quality reads are assigned as unclassified rather than given a wrong taxonomic label (Figure 5B). When splitting the taxonomic correctness per species, results within a species for HAC, SUP, Duplex, and Perfect quality were generally in line with each other (Figure 6). However, differences were substantial between species, with 100% correctness for *B. aphidicola*, *C. trachomatis*, and *S. pneumoniae* at the SUP level. This high degree of correctness was maintained for the HAC model with 100%, 99.9%, and 97.4% for *B. aphidicola, C. trachomatis,* and *S. pneumoniae*, respectively. On the other hand, the deepest taxonomic rank of *S. aureus* was at the genus level. This worsened for *E. coli*, which was classified at the family level. *B. longum*, *L. plantarum*, and *T. maritima* had correct predictions that were distributed over the species, genus, and family ranks. Finally, *M. genitalium* was mostly classified at the root level (data not shown). Compared to Argo, the ContextIdentifier has a much higher degree of correctly assigning taxonomy. Argo resulted mostly in unclassified ARG-containing reads (S2, Figure 8). Nevertheless, because the tool either classifies correctly at species-level or gives no classification at all, it scores perfectly in terms of precision.

**Figure 5.**
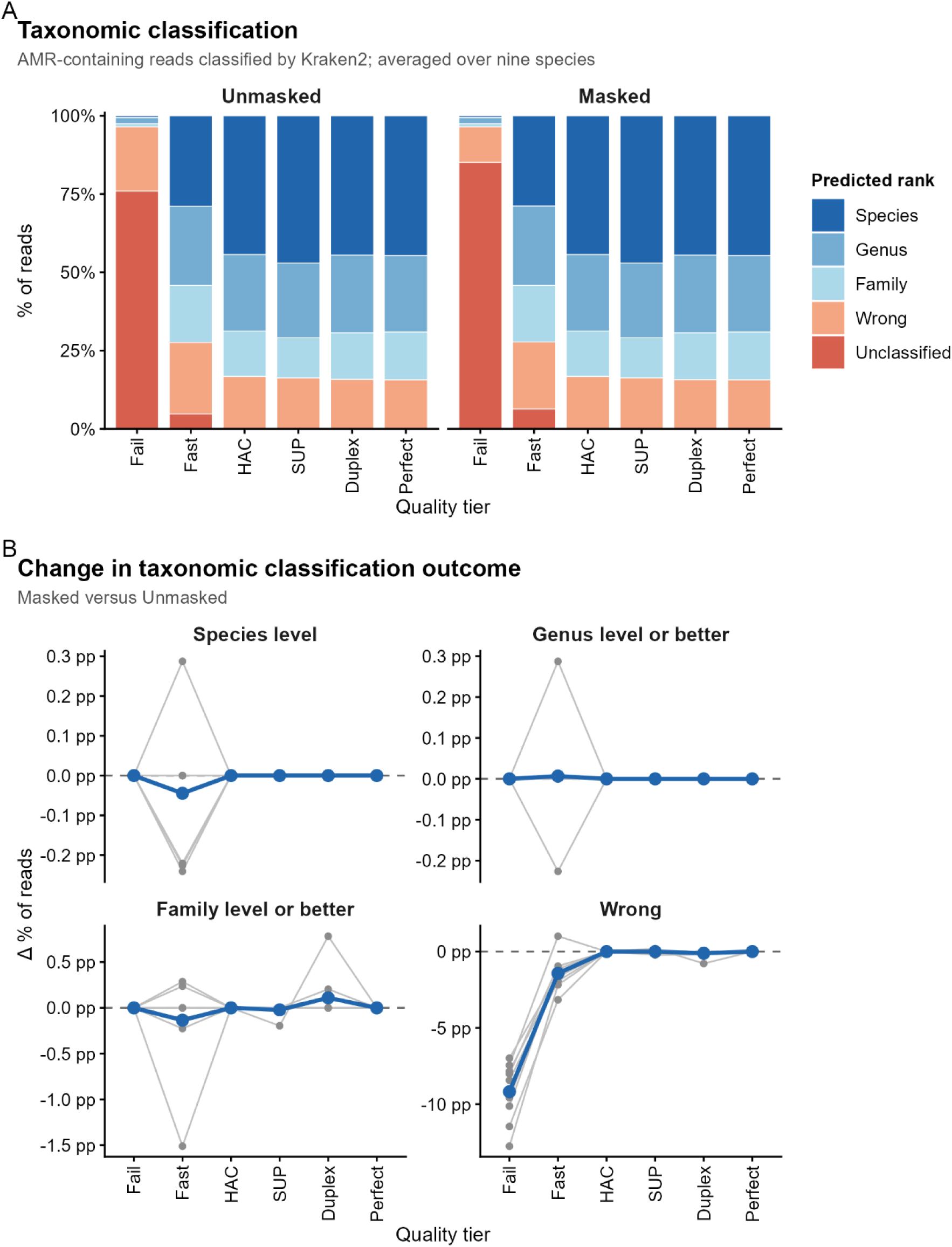
Comparison of taxonomic classification between masked and unmasked reads. **A.** Bar plots of the percentage of reads correctly predicted at a certain taxonomic rank for different quality tiers. Percentages are averaged over nine species. Colours indicate classification at the species (dark blue), genus (medium blue), or family level (light blue). A misclassification or a higher taxonomic rank than family results in the wrong label (orange). No classification from Kraken2 is denoted as unclassified (red). **B.** The change per quality tier between masked and unmasked. Change is expressed in change percentage points (Δ pp), which is the absolute difference between the masked and unmasked correctness. Grey lines represent individual species, and the blue line shows the overall mean change. Species-level is the percentage of reads classified to the correct species; genus level or better is the percentage classified to the correct species or to the correct genus (including a different species of that genus); family level or better is the percentage classified to the correct species, genus or family; wrong is the percentage assigned to an incorrect taxon. Note that for the wrong class, a decrease is equal to an improvement.

**Figure 6.**
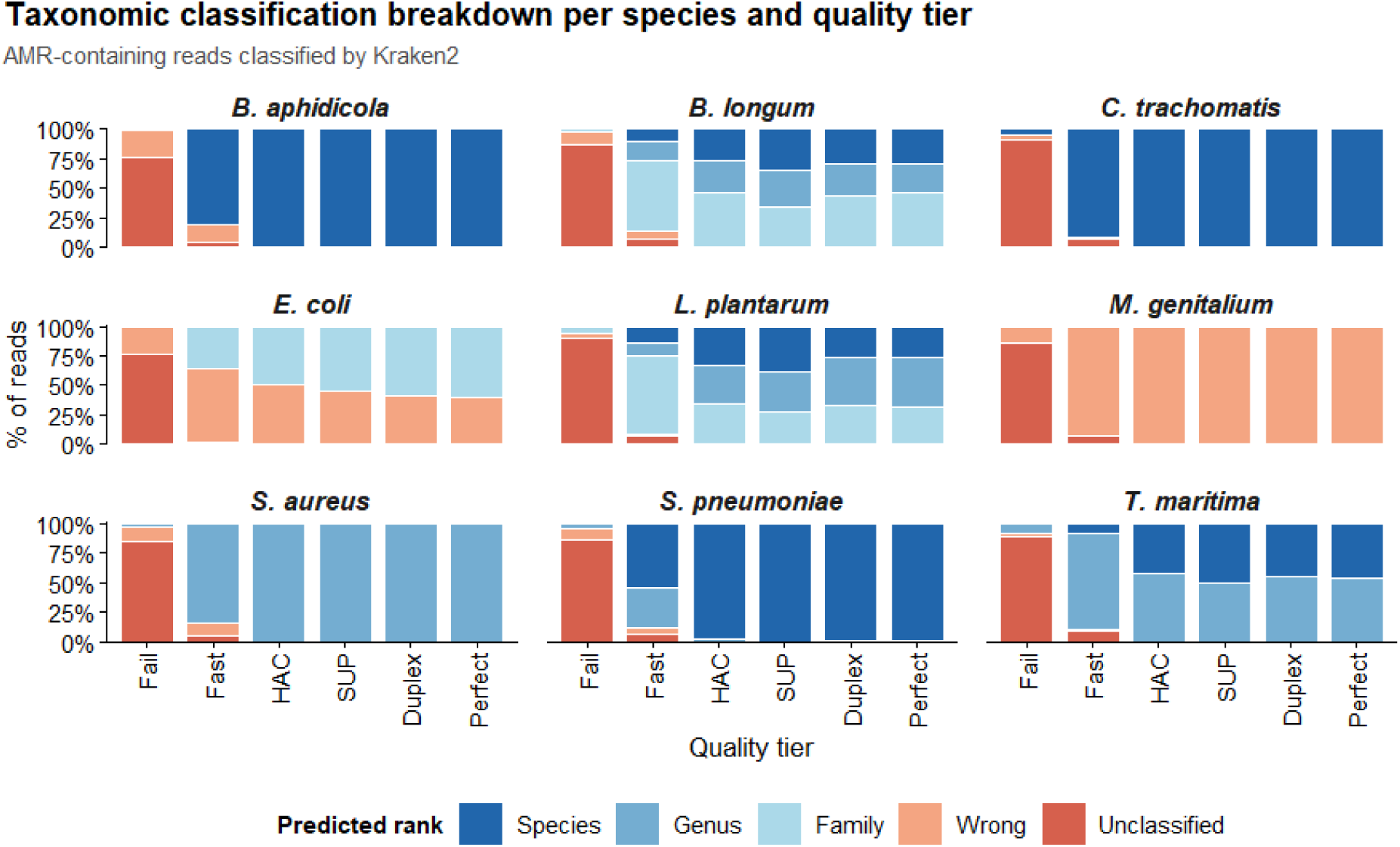
Bar plots per species and per ONT quality tier showing the percentage of reads with a correct taxonomic label from Kraken2 at the species (dark blue), genus (medium blue), or family level (light blue). A misclassification or a higher taxonomic rank than family results in the wrong label (orange). No classification from Kraken2 is denoted as unclassified (red).

### Use case

The workflow was used as an additional analysis tool on an external dataset, i.e., the published dataset by Elton et al. 2025. The study includes a metagenomic dataset from sites within a primary care companion animal veterinary hospital. Samples were sequenced with MinION, and reads were analysed for ARGs, plasmids, and taxonomy. The data were retrieved from the European Nucleotide Archive (Project: PRJEB84924) and reanalysed with the ContextIdentifier workflow. Beta-lactamases and aminoglycosides were the two most dominantly identified ARG classes (Figure 7A), having a total of 1,920 and 942 ONT reads, respectively. Rooms with the highest prevalence of ARGs were the medical preparation area (1,232 reads), the dog ward (892 reads), the pharmacy/drinking room (359 reads), the surgical preparation area (330 reads), the cat ward (270 reads), and the veterinarian workstation room (227 reads). For each ARG containing read, it was predicted whether it originates from a plasmid (Figure 7B). The three ARG classes with the most ONT reads from a plasmid origin were the beta-lactamases (796 reads), aminoglycosides (568 reads), and sulphonamides (239 reads). Sets of ARG-containing ONT reads were analysed for taxonomic depth with Kraken2 (Figure 7C, S3). 41% of ONT reads were unclassified by Kraken2. In total, only 11% of reads were classified at the species-level. When inheriting the Kraken2 parameters of Elton et al. 2025 [confidence score 0, Standard plus Refseq protozoa & fungi database (26-02-2026)], 91% of reads were identified at the species-level (S4).

**Figure 7.**
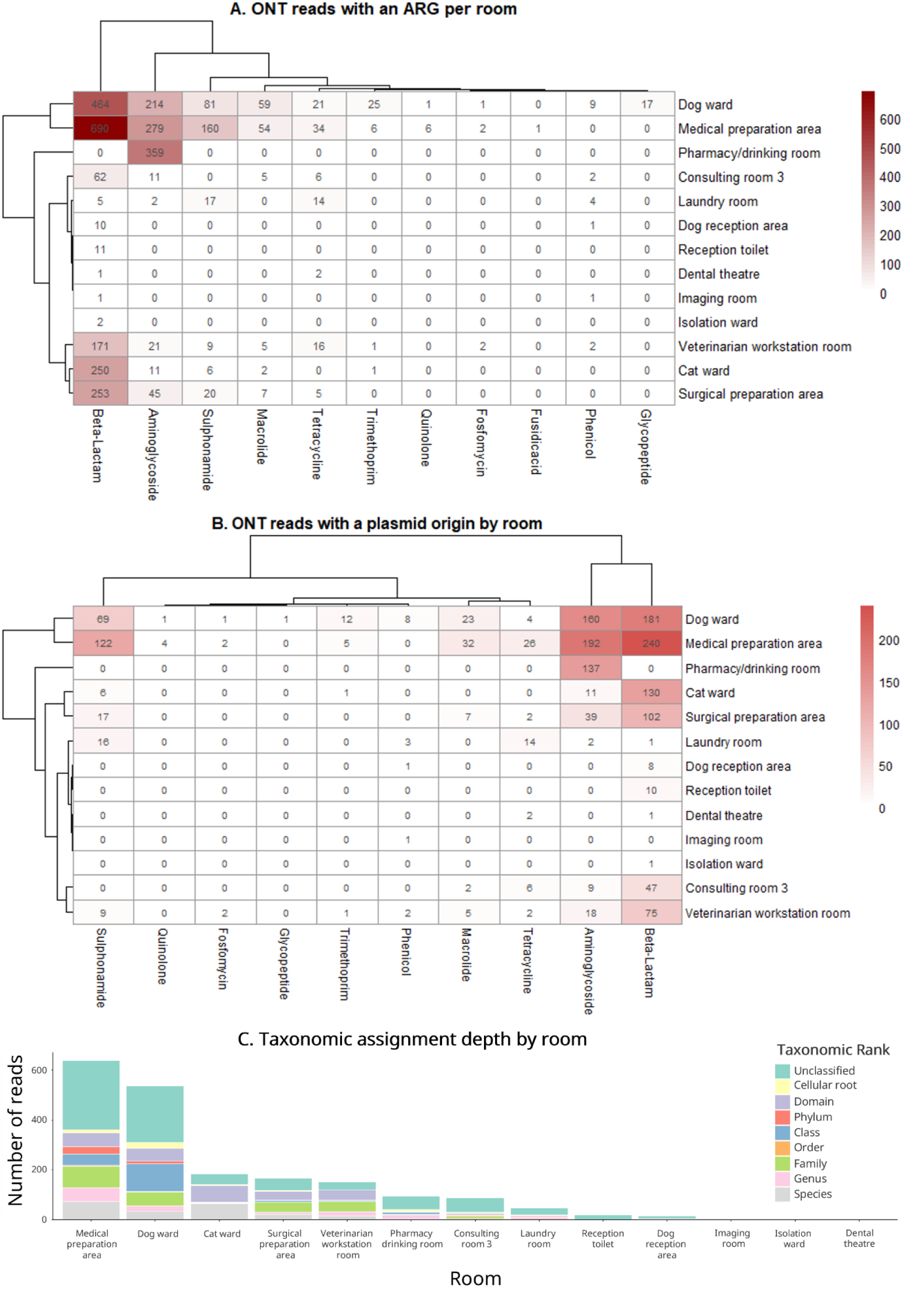
Reanalysis of the metagenomic ONT data from Elton et al. 2025 according to the workflow as described in the implementation section. **A.** Heatmap showing the number of ONT reads that have been identified to contain an ARG, stratified by room and ARG class. **B.** Heatmap showing the number of ONT reads that are classified by PlasClass to have a plasmid origin. **C.** Stacked bar plots of the deepest identified taxonomic rank by Kraken2 per room. The Y-axis shows the number of ONT reads that contain an ARG. Kraken2 settings were inherited from the implementation section: confidence score 0.1, the core_nt database.

## Discussion

A Nextflow workflow, called ContextIdentifier, was developed to identify ARGs from unassembled ONT reads, leveraging the full ONT read for taxonomic inference and determining whether its origin is from the chromosome or plasmid. The workflow was validated with an *in silico* simulated ONT library, mimicking failed reads, reads basecalled by the FAST, HAC, SUP, and Duplex model, and Perfect reads, where no errors were introduced.

The design of our workflow contributes to more streamlined AMR monitoring. In an AMR surveillance study, it is crucial to identify the ARGs. Moreover, linking those ARGs to a bacterial species creates even more valuable information [41]. Since assembly-based approaches could fail to recover ARGs from complex metagenomic datasets [9–11], a long-read alignment strategy is chosen to acquire all ARGs, including low-abundance ARGs. The workflow demonstrated the ability to recover 99% of simulated ARG-containing ONT reads at a quality of HAC or better. This implies that with current ONT basecalling models, the accuracy is sufficient to find the specific reads that contain an ARG. Historically, ONT was known for the high error rate, but improvements in the chemistry and basecalling models nowadays allow for direct annotation from the unassembled reads [42,43].

KMA accurately identifies the ARG in ONT reads from the HAC, SUP, Duplex, and Perfect simulated libraries. The lower performance of the Fast and Fail libraries predominantly comes from misclassifications of the beta-lactamases. The beta-lactamases have the most database entries (2,031/3,212 ResFinder entries as of 10-03-2026 [26]) and are a family of highly homologous sequences, making correct identification more difficult. Therefore, it is expected that beta-lactamases decrease first in accuracy.

The primary motivation of our workflow was to aim for an improved taxonomic inference of an ARG-containing read without assembly. Our workflow predicts the taxonomy with Kraken2 for reads that have the ARG masked (N base repeat region). Kraken2 ignores k-mers with ambiguous bases when calculating the confidence score. Consequently, potentially raises the precision by having relatively more k-mers assigned to the true species. Nine different taxa were tested, and overall, masking did not improve the taxonomic classification correctness. It did, however, reduce misclassification of low-quality reads by labelling more reads as unclassified. So, unfortunately, this strategy did not contribute to a better taxonomic resolution.

When splitting taxonomic results on the nine different species, results were quite diverse. Starting with *B. aphidicola*, *C. trachomatis*, and *S. pneumoniae*, which were almost 100% correctly identified at the species-level for the HAC and better quality simulated ONT reads. The simulated reads for *S. aureus* and *E. coli* have their deepest correct taxonomic ranks at genus and family level, respectively. These findings are in line with previous Kraken2 benchmarking [44]. *Staphylococcus* is a dense clade in the database with over 10,000 unique strains. When introducing some ambiguity, the lowest common ancestor (LCA) of matching taxa easily changes to the genus level. *E. coli* is particularly challenging to identify correctly, which is likely driven by *Shigella*, a genus that is highly similar to *E. coli*, pushing Kraken2 prediction up to the family level [44,45]. Reads belonging to *M. genitalium* were either classified as root or unclassified. The *M. genitalium* genome is just 580 kb, making it extremely small compared to other prokaryotic genomes [46–48]. Such a small genome results in fewer species-unique k-mers, and if the majority of k-mers match with unrelated species, the LCA collapses to the root level. The database and the Kraken2 confidence score can also contribute to the different taxonomic inference results across species [49]. Future work should be invested in testing the effect of the available Kraken2 databases [50]. In addition, work should be invested in exploring the effect of mobile genetic elements on taxonomic classification. It can be assumed that inferring taxonomy from sequences exposed to horizontal gene transfer has little success. Simultaneously, the validation approach is now centred on chromosomal ARGs, resulting in what is presumably an overestimation of the accuracy of taxonomic classification in a true biological sample.

The performance of each basecalling model can be evaluated by aligning the different performance results. Overall, the SUP model showed the best performance. Strikingly, the SUP model outperformed the Perfect reads, the library without errors. The major difference between the SUP and Perfect library is mean read length: 20,000 and 10,000 bp, respectively. Giving evidence that not only are errors an important factor, but read length plays an important role as well, which could be an interesting parameter to pivot on in future simulation studies.

The workflow was compared to two existing AMR profilers for long-read sequences. Comparison among the tools revealed that each tool is tailored for its specific circumstances. Starting with Amira [18], although this tool is designed for long-read sequences, it is designed for bacterial isolates. The developers of Amira argue that a species-specific reference pan-genome could be generalized for other species, the low sensitivity of approximately 10% does not support this claim. For this study, 54 simulation datasets were compiled; thirteen resulted in Amira output, of which seven results originate from *E. coli*, the same species as the chosen reference pan-genome [39]. Together with the fact that Amira does not help determine taxonomy in metagenomic datasets, this makes the tool unsuited for AMR surveillance studies with microbial communities. Argo, on the other hand, is in terms of finding ARG-containing reads, only performing slightly less than the ContextIdentifier. However, assigning the correct AMR family is less successful for Argo, especially for highly populated AMR families, such as blaOXA. Unlike Amira, Argo allows for taxonomic classification, which either reaches species-level resolution or results in no classification. Therefore, Argo allows for precise taxonomic classifications, but it is limited in the number of these assignments. Upon comparing these tools, aimed at metagenomic long-read sequencing, Amira is unsuited. Argo aids to the fact that it can give highly accurate species-level predicament. To be able to pick up the most ARG-containing reads and correct ARG assignments, the ContextIdentifier results in the highest overall performance.

The workflow was applied to published (FAIR and Open) long-read data [40] as a supportive real-world analysis. The authors performed ONT metagenomic sequencing throughout a primary care companion animal veterinary hospital. The project’s data were reanalysed with the ContextIdentifier workflow. Originally, ARGs were directly identified from the read with KmerResistance [51,52] in combination with ResFinder [26] and KmerFinder (now known as SpeciesFinder) [53,54]. Because of the different reported units, results cannot be directly compared. Elton et al. (2025) reported the number of distinct ARGs detected; here, the number of reads with an ARG is reported. This direct read-based approach focuses on ARG identification as well as prevalence. Looking at the ARG prevalence in the animal hospital, Elton et al. (2025) labelled four rooms with the greatest number of unique ARGs, which were the medical preparation area, dog ward, surgical preparation area, and veterinarian workstation room. On top of these four rooms, the pharmacy/drinking room and cat ward qualify after reanalysis as potential ARG hotspots too in terms of ARG-containing reads. The authors reasoned that the pharmacy and cat ward have less animal exposure and/or animal movement; therefore, in line with their findings of few ARGs. However, upon reanalysis, the cat ward might be among the busiest rooms with ARG exposure as well. Harder to explain is the ARG read count for rooms without animal exposure, such as the pharmacy/drinking room. The exact situation of those rooms is unknown, but a potential cross-contamination should not be ruled out, which emphasizes the importance of good hygiene practices.

The second analysis focuses on the plasmids that were detected. Elton et al. (2025) applied PlasmidFinder [55] to search for available plasmids. The disadvantage is that PlasmidFinder relies on the presence of a replicon, potentially missing many reads originating from a plasmid that lacks a replicon sequence. Here, we use PlasClass [33], a model that classifies each sequence as whether it comes from a plasmid or not. It does not rely on any marker sequences. This approach helps to identify the plasmid-originating reads. However, it does not precisely tell which plasmid. This difference in approach is highlighted by the fact that 38 plasmids were identified by Elton et al. (2025), while PlasClass identified 1,773 reads with a plasmid origin. PlasClass could be used to screen the entire metagenomic dataset to identify all plasmid-derived sequences. PlasmidFinder can be a subsequent step to identify the associated plasmid.

Finally, taxonomic classification was repeated. In both the original paper and our workflow, Kraken2 was used. Notable differences were that originally the confidence score was 0; here, a score of 0.1 was chosen. In addition, the authors chose the NCBI Standard RefSeq indexes Plus Protozoa and fungi; instead, the core_nt Database was chosen as a reference. Taxonomic distributions were incomparable due to the fact that, overall, only 11% of reads were identified at the species-level. This is the result of increasing the confidence score from 0 to 0.1. A higher confidence score increases precision, but it lowers resolution. Correctly identifying species is key in AMR surveillance. However, as seen from the high proportion of reads classified at higher taxonomic levels or unclassified, it is still difficult to directly predict taxonomy from an ONT read.

## Conclusion

We developed a workflow that accurately identifies ONT reads that encode an ARG from metagenomic workflows without assembling the reads. Simulated ONT libraries show that the HAC model is precise enough for identifying ARGs. This workflow has the potential to be utilized in a low-prevalence setting where ARG numbers are usually very low. The tool predicts the taxonomy directly from the read. However, taxonomic classification is still difficult and greatly depends on the target species. In an attempt to improve taxonomic resolution, it has been shown that masking ARGs did not help compared to the unmasked reads. Taken together, the workflow can be an addition to the AMR surveillance toolbox to specifically find the subset of ARG-containing reads and investigate ARG prevalence.

## Availability of supporting source code and requirements

• Project name: Context Identification

• Project home page: https://git.wur.nl/implementationandstandardisation/WBVR-contextidentification

• Operating system: Linux

• Programming Language: Python, Nextflow

•Other requirements: Conda, Python 3.5 or higher

• License: GPL-3.0

## Data Availability

The Nextflow-implemented workflow is freely available on GitLab https://git.wur.nl/implementationandstandardisation/WBVR-contextidentification [22] under the GPLv3 license. Contact us at for any issues you may have found with the collected data or for any possibilities to help expand upon the data/research. Simulated ONT libraries are available under the ENA project https://www.ebi.ac.uk/ena/browser/view/PRJEB112408. Plots were generated in R, and the analysis is available in the Validation directory https://git.wur.nl/implementationandstandardisation/WBVR-contextidentification/-/tree/main/Validation. Supplementary material is available as a PDF in the repository https://git.wur.nl/implementationandstandardisation/WBVR-contextidentification/-/blob/main/Supplementary/SupplementaryContextIdentification.pdf.

## List of abbreviations

AMR: Antimicrobial Resistance
ARG: Antibiotic Resistance Gene
Contigs: Contiguous sequences
HAC: High-Accuracy
LCA: Lowest Common Ancestor
ONT: Oxford Nanopore Technologies
SUP: Super-Accuracy

## Declarations

### Ethics approval and consent to participate

Not applicable

### Authors’ contributions

Writing – original draft: T.R.J.D.; conceptualization: T.R.J.D., F.H., V.A., Formal analysis: T.R.J.D., Funding acquisition: D.S., Software: T.R.J.D., Validation: T.R.J.D., Writing – review & editing: T.R.J.D., D.S., V.A..

## Acknowledgements

This work is part of the WUR knowledge base project One Microbiome (KB-54-000-009), a project in collaboration with Wageningen Plant Research, Wageningen Food & Biobased Research, and Wageningen Bioveterinary Research (2025-2028). Financially supported by the Dutch Ministry of Agriculture, Fisheries, Food security, and Nature.

## References

1. Velazquez-Meza ME, Galarde-López M, Carrillo-Quiróz B, Alpuche-Aranda CM. Antimicrobial resistance: One Health approach. Vet World. 2022; doi: 10.14202/vetworld.2022.743-749.

2. De Kraker MEA, Stewardson AJ, Harbarth S. Will 10 Million People Die a Year due to Antimicrobial Resistance by 2050? PLOS Med. 2016; doi: 10.1371/journal.pmed.1002184.

3. Murray CJL, Ikuta KS, Sharara F, Swetschinski L, Robles Aguilar G, Gray A, et al.. Global burden of bacterial antimicrobial resistance in 2019: a systematic analysis. The Lancet. 2022; doi: 10.1016/S0140-6736(21)02724-0.

4. Djordjevic SP, Jarocki VM, Seemann T, Cummins ML, Watt AE, Drigo B, et al.. Genomic surveillance for antimicrobial resistance — a One Health perspective. Nat Rev Genet. 2024; doi: 10.1038/s41576-023-00649-y.

5. Turnidge JD, Meleady KT. Antimicrobial Use and Resistance in Australia (AURA) surveillance system: coordinating national data on antimicrobial use and resistance for Australia. Aust Health Rev. 2017; doi: 10.1071/AH16238.

6. Pillay S, Calderón-Franco D, Urhan A, Abeel T. Metagenomic-based surveillance systems for antibiotic resistance in non-clinical settings. Front Microbiol. 2022; doi: 10.3389/fmicb.2022.1066995.

7. Peng K, Li C, Wang Q, Xin X, Wang Z, Li R. The applications and advantages of nanopore sequencing in bacterial antimicrobial resistance surveillance and research. Npj Antimicrob Resist. 2025; doi: 10.1038/s44259-025-00157-5.

8. Bloemen B, Gand M, Ringenier M, Bogaerts B, Vanneste K, Marchal K, et al.. Overcoming challenges in metagenomic AMR surveillance with nanopore sequencing: a case study on fluoroquinolone resistance. Front Microbiol. 2025; doi: 10.3389/fmicb.2025.1614301.

9. Kerkvliet JJ, Bossers A, Kers JG, Meneses R, Willems R, Schürch AC. Metagenomic assembly is the main bottleneck in the identification of mobile genetic elements. PeerJ. 2024; doi: 10.7717/peerj.16695.

10. Yorki S, Shea T, Cuomo CA, Walker BJ, LaRocque RC, Manson AL, et al.. Comparison of long- and short-read metagenomic assembly for low-abundance species and resistance genes. Brief Bioinform. 2023; doi: 10.1093/bib/bbad050.

11. Abramova A, Karkman A, Bengtsson-Palme J. Metagenomic assemblies tend to break around antibiotic resistance genes. BMC Genomics. 2024; doi: 10.1186/s12864-024-10876-0.

12. Chen X, Yin X, Xu X, Zhang T. Species-resolved profiling of antibiotic resistance genes in complex metagenomes through long-read overlapping with Argo. Nat Commun. 2025; doi: 10.1038/s41467-025-57088-y.

13. Chen X, Yin X, Xu X, Zhang T. Species-resolved profiling of antibiotic resistance genes in complex metagenomes through long-read overlapping with Argo. Nat Commun. 2025; doi: 10.1038/s41467-025-57088-y.

14. Boratyn GM, Thierry-Mieg J, Thierry-Mieg D, Busby B, Madden TL. Magic-BLAST, an accurate RNA-seq aligner for long and short reads. BMC Bioinformatics. 2019; doi: 10.1186/s12859-019-2996-x.

15. on behalf of the REHAB consortium, Gweon HS, Shaw LP, Swann J, De Maio N, AbuOun M, et al.. The impact of sequencing depth on the inferred taxonomic composition and AMR gene content of metagenomic samples. Environ Microbiome. 2019; doi: 10.1186/s40793-019-0347-1.

16. Tsang H, Moss M, Fedewa G, Farag S, Quang D, Rakov AV, et al.. NastyBugs: A simple method for extracting antimicrobial resistance information from metagenomes. F1000Research. 2017; doi: 10.12688/f1000research.12781.1.

17. Maboni G, Baptista RDP, Wireman J, Framst I, Summers AO, Sanchez S. Three Distinct Annotation Platforms Differ in Detection of Antimicrobial Resistance Genes in Long-Read, Short-Read, and Hybrid Sequences Derived from Total Genomic DNA or from Purified Plasmid DNA. Antibiotics. 2022; doi: 10.3390/antibiotics11101400.

18. Anderson D, Lima L, Le T, Judd L, Wick R, Iqbal Z. Amira: detection of AMR genes directly from long reads using gene-space de Bruijn graphs. 2025; doi: 10.1101/2025.05.16.654303.

19. Clausen PTLC, Aarestrup FM, Lund O. Rapid and precise alignment of raw reads against redundant databases with KMA. BMC Bioinformatics. 2018; doi: 10.1186/s12859-018-2336-6.

20. Lipovac J, Šikić M, Vicedomini R, Križanović K. MADRe: Strain-level metagenomic classification through assembly-driven database reduction. GigaScience. 2026; doi: 10.1093/gigascience/giag030.

21. Delgado LF, Ortís Sunyer J, Laczny CC, Hickl O, May P, Wilmes P. PathoFact 2.0: an integrative pipeline for the prediction of antimicrobial resistance genes, virulence factors, toxins and toxin-associated proteins, and biosynthetic gene clusters in metagenomes. GigaScience. 2026; doi: 10.1093/gigascience/giag062.

22. Dijkstra TRJ, Schokker D(2026, May 20). WBVR-contextidentification. Zenodo (Version 1.0). DOI.org (Datacite). doi: 10.5281/ZENODO.20308289.

23. Di Tommaso P, Chatzou M, Floden EW, Barja PP, Palumbo E, Notredame C. Nextflow enables reproducible computational workflows. Nat Biotechnol. 2017; doi: 10.1038/nbt.3820.

24. Li H. Minimap2: pairwise alignment for nucleotide sequences. Birol I, editor. Bioinformatics. 2018; doi: 10.1093/bioinformatics/bty191.

25. Li H. New strategies to improve minimap2 alignment accuracy. Alkan C, editor. Bioinformatics. 2021; doi: 10.1093/bioinformatics/btab705.

26. Bortolaia V, Kaas RS, Ruppe E, Roberts MC, Schwarz S, Cattoir V, et al.. ResFinder 4.0 for predictions of phenotypes from genotypes. J Antimicrob Chemother. 2020; doi: 10.1093/jac/dkaa345.

27. Li H, Handsaker B, Wysoker A, Fennell T, Ruan J, Homer N, et al.. The Sequence Alignment/Map format and SAMtools. Bioinformatics. 2009; doi: 10.1093/bioinformatics/btp352.

28. seqtk. https://github.com/lh3/seqtk Accessed 2026 Apr 29.

29. Quinlan AR, Hall IM. BEDTools: a flexible suite of utilities for comparing genomic features. Bioinformatics. 2010; doi: 10.1093/bioinformatics/btq033.

30. Wood DE, Lu J, Langmead B. Improved metagenomic analysis with Kraken 2. Genome Biol. 2019; doi: 10.1186/s13059-019-1891-0.

31. Huddleston JR. Horizontal gene transfer in the human gastrointestinal tract: potential spread of antibiotic resistance genes. Infect Drug Resist. 2014; doi: 10.2147/IDR.S48820.

32. Ondov BD, Bergman NH, Phillippy AM. Interactive metagenomic visualization in a Web browser. BMC Bioinformatics. 2011; doi: 10.1186/1471-2105-12-385.

33. Pellow D, Mizrahi I, Shamir R. PlasClass improves plasmid sequence classification. Pertea M, editor. PLOS Comput Biol. 2020; doi: 10.1371/journal.pcbi.1007781.

34. Krawczyk PS, Lipinski L, Dziembowski A. PlasFlow: predicting plasmid sequences in metagenomic data using genome signatures. Nucleic Acids Res. 2018; doi: 10.1093/nar/gkx1321.

35. Schwengers O, Barth P, Falgenhauer L, Hain T, Chakraborty T, Goesmann A. Platon: identification and characterization of bacterial plasmid contigs in short-read draft assemblies exploiting protein sequence-based replicon distribution scores. Microb Genomics. 2020; doi: 10.1099/mgen.0.000398.

36. Pradier L, Tissot T, Fiston-Lavier A-S, Bedhomme S. PlasForest: a homology-based random forest classifier for plasmid detection in genomic datasets. BMC Bioinformatics. 2021; doi: 10.1186/s12859-021-04270-w.

37. Wick R. Badread: simulation of error-prone long reads. J Open Source Softw. 2019; doi: 10.21105/joss.01316.

38. Chen X: Argo database. Zenodo; https://zenodo.org/doi/10.5281/zenodo.15356208 (2025). Accessed 2026 Oct 28.

39. Anderson D: *Escherichia coli* panRG. figshare; https://figshare.com/articles/dataset/_i_Escherichia_coli_i_panRG/28723748 (2025). Accessed 2026 Oct 28.

40. Elton L, Mateos AD, Frosini SM, Jepson R, Rofael S, McHugh TD, et al.. A metagenomic approach to One Health surveillance of antimicrobial resistance in a UK veterinary centre. Microb Genomics. 2025; doi: 10.1099/mgen.0.001471.

41. Diallo OO, Baron SA, Abat C, Colson P, Chaudet H, Rolain J-M. Antibiotic resistance surveillance systems: A review. J Glob Antimicrob Resist. 2020; doi: 10.1016/j.jgar.2020.10.009.

42. Davis JM, Gagalova KK, Sanglard LMVP, Cuellar S, Gibberd MR, Naim F. Benchmarking methods for genome annotation using nanopore direct RNA in a non-model crop plant. Ouangraoua A, editor. Bioinforma Adv. 2026; doi: 10.1093/bioadv/vbag030.

43. Helsmoortel M, Sentausa E, Villain A, Tran V-D, Santiago-Allexant E, Beaulieu C, et al.. Oxford Nanopore enhanced accuracy of long-read amplicons applied to microbial whole-genome sequencing. Zhang L, editor. Microbiol Spectr. 2026; doi: 10.1128/spectrum.02856-25.

44. Govender KN, Eyre DW. Benchmarking taxonomic classifiers with Illumina and Nanopore sequence data for clinical metagenomic diagnostic applications. Microb Genomics. 2022; doi: 10.1099/mgen.0.000886.

45. Chattaway MA, Schaefer U, Tewolde R, Dallman TJ, Jenkins C. Identification of Escherichia coli and Shigella Species from Whole-Genome Sequences. Ledeboer NA, editor. J Clin Microbiol. 2017; doi: 10.1128/JCM.01790-16.

46. Fraser CM, Gocayne JD, White O, Adams MD, Clayton RA, Fleischmann RD, et al.. The Minimal Gene Complement of *Mycoplasma genitalium*. Science. 1995; doi: 10.1126/science.270.5235.397.

47. Su CJ, Baseman JB. Genome size of Mycoplasma genitalium. J Bacteriol. 1990; doi: 10.1128/jb.172.8.4705-4707.1990.

48. Thompson CC, Vieira NM, Vicente ACP, Thompson FL. Towards a genome based taxonomy of Mycoplasmas. Infect Genet Evol. 2011; doi: 10.1016/j.meegid.2011.07.020.

49. Liu Y, Ghaffari MH, Ma T, Tu Y. Impact of database choice and confidence score on the performance of taxonomic classification using Kraken2. aBIOTECH. 2024; doi: 10.1007/s42994-024-00178-0.

50. Wood D, Salzberg S, Lu J, Breitwieser F, Pockrandt C, Zimin A, et al.: Kraken 2, KrakenUniq and Bracken indexes. https://benlangmead.github.io/aws-indexes/k2 Accessed 2026 May 19.

51. Clausen PTLC, Aarestrup FM, Lund O. Rapid and precise alignment of raw reads against redundant databases with KMA. BMC Bioinformatics. 2018; doi: 10.1186/s12859-018-2336-6.

52. Clausen PTLC, Zankari E, Aarestrup FM, Lund O. Benchmarking of methods for identification of antimicrobial resistance genes in bacterial whole genome data. J Antimicrob Chemother. 2016; doi: 10.1093/jac/dkw184.

53. Hasman H, Saputra D, Sicheritz-Ponten T, Lund O, Svendsen CA, Frimodt-Møller N, et al.. Rapid Whole-Genome Sequencing for Detection and Characterization of Microorganisms Directly from Clinical Samples. Tang Y-W, editor. J Clin Microbiol. 2014; doi: 10.1128/JCM.02452-13.

54. Larsen MV, Cosentino S, Lukjancenko O, Saputra D, Rasmussen S, Hasman H, et al.. Benchmarking of Methods for Genomic Taxonomy. Land GA, editor. J Clin Microbiol. 2014; doi: 10.1128/JCM.02981-13.

55. Carattoli A, Zankari E, García-Fernández A, Voldby Larsen M, Lund O, Villa L, et al.. In silico detection and typing of plasmids using PlasmidFinder and plasmid multilocus sequence typing. Antimicrob Agents Chemother. 2014; doi: 10.1128/AAC.02412-14.

