## Supplementary for "A Nextflow pipeline to identify long reads with antibiotic resistance genes and infer taxonomy"

## S1

***Table 1.*** *Conversion table between the Resfinder AMR gene name and the Escherichia coli panidx name.*

| ResFinder name | Escherichia coli panidx name |
| --- | --- |
| catB10_1_AJ878850 | catB8aac6IbNG_0520521 |
| blaSGM-5_1_NG049987 | blaSGM5NG_0499871 |
| aac(3)-Ib_1_L06157 | aac3Ibaac6IbNG_0472101 |
| dfrA3_1_J03306 | dfrA3NG_0477261 |
| blaOXY-2-7_7_Z49084 | blaOXY69NG_0884371 |
| blaOXA-164_1_GU831575 | blaOXA1178NG_1486651 |
| blaOXA-66_1_AY750909 | blaOXA409NG_0496981 |
| blaCMY-71_1_JQ711184 | blaCMY54NG_0488491 |
| dfrA30_1_AM997279 | dfrA3NG_0477261 |
| blaOXA-532_1_KX609247 | blaOXA409NG_0496981 |

## S2

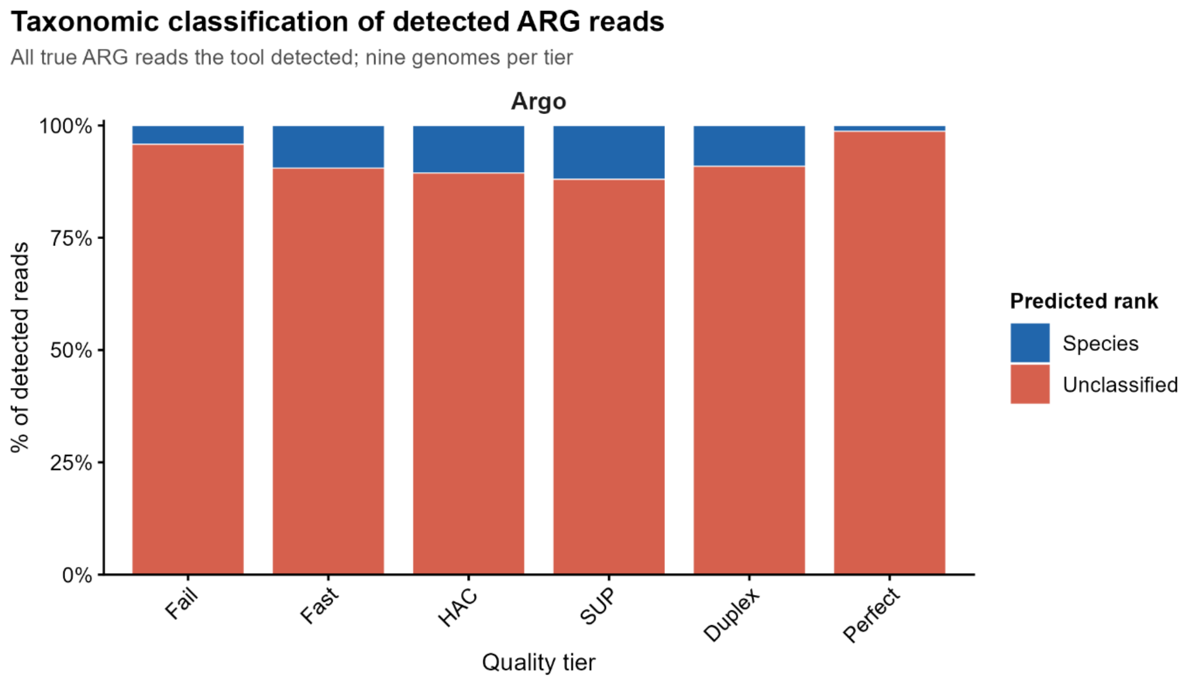



***Figure 1.*** *The proportion of AMR genes that have been assigned by Argo either correctly at species-level or has no taxonomic assignment.*

# S3

***Table 4.** Total ONT reads that contain an ARG when analysing data from Elton et al. 2025 with the workflow as described in the implementation section. Each set of reads is split into the number of reads identified at the deepest taxonomic rank. Taxonomic classification was performed with Kraken2.*

| Room | Total reads | unclassified | cellular root | domain | phylum | class | order | family | genus | species |
| --- | --- | --- | --- | --- | --- | --- | --- | --- | --- | --- |
| Medical preparation area | 639 | 277 | 13 | 57 | 29 | 46 | 4 | 84 | 57 | 72 |
| Dog ward | 536 | 226 | 24 | 51 | 10 | 112 | 3 | 54 | 21 | 35 |
| Cat ward | 183 | 42 | 5 | 66 | 1 | 0 | 0 | 3 | 3 | 63 |
| Surgical preparation area | 166 | 49 | 3 | 36 | 2 | 6 | 0 | 40 | 9 | 21 |
| Veterinarian workstation room | 152 | 32 | 1 | 40 | 2 | 5 | 0 | 40 | 16 | 16 |
| Pharmacy/drinking room | 94 | 53 | 9 | 1 | 1 | 8 | 0 | 3 | 16 | 3 |
| Consulting room 3 | 87 | 58 | 3 | 6 | 0 | 2 | 5 | 8 | 4 | 1 |
| Laundry room | 48 | 29 | 2 | 3 | 3 | 3 | 0 | 0 | 8 | 0 |
| Reception toilet | 19 | 19 | 0 | 0 | 0 | 0 | 0 | 0 | 0 | 0 |
| Dog reception area | 16 | 12 | 1 | 0 | 0 | 1 | 0 | 2 | 0 | 0 |
| Imaging room | 3 | 2 | 0 | 0 | 0 | 0 | 0 | 0 | 1 | 0 |
| Isolation ward | 3 | 0 | 1 | 2 | 0 | 0 | 0 | 0 | 0 | 0 |
| Dental theatre | 2 | 2 | 0 | 0 | 0 | 0 | 0 | 0 | 0 | 0 |

# S4

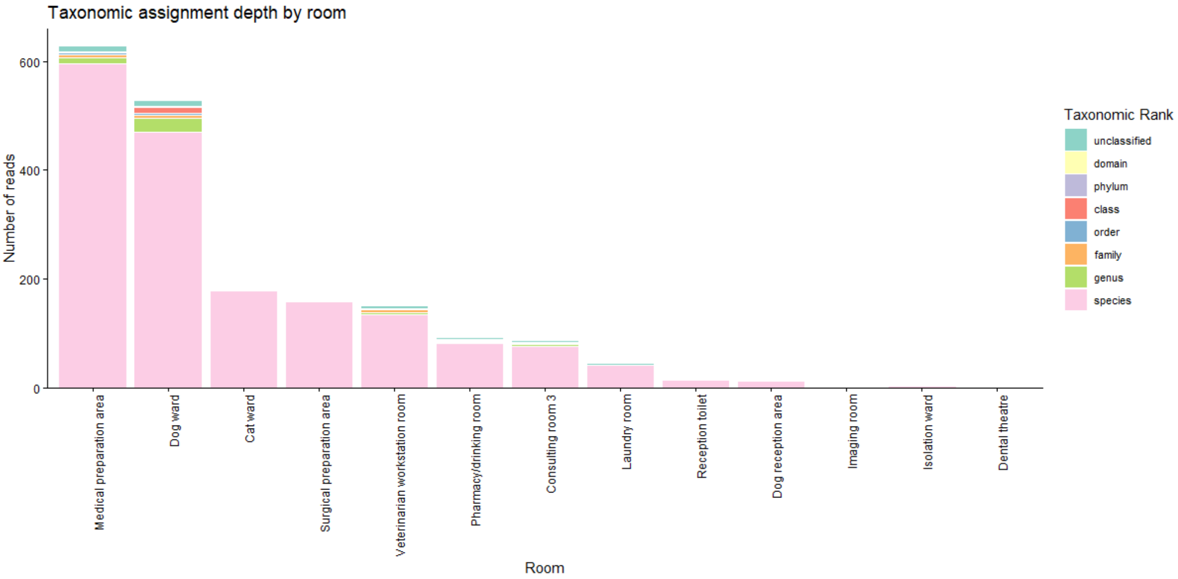


***Figure 6.*** *Stacked bar plots of the deepest identified taxonomic rank by Kraken2 per room for the Elton et al. 2025 data according to the workflow as described in the implementation section. The Y-axis shows the number of ONT reads that contain an ARG. Kraken2 settings were according to Elton et al. 2025: confidence score 0, Standard plus Refseq protozoa & fungi database (26-02-2026).*
